# Fixation probability on metapopulations with asymmetric migration

**DOI:** 10.64898/2026.12.01.770485

**Authors:** Akanksha Singh, Arne Traulsen, Nikhil Sharma

## Abstract

A metapopulation is a collection of subpopulations (demes) connected through migration. Classic studies show that a mutation has the same probability of fixation in all metapopulations where migration inflow equals outflow for each deme. Such metapopulations are called circulations. A subset of circulations is the case in which migration is equal among all connected demes, i.e., migration is symmetric in such a metapopulation. However, real populations rarely show symmetric migration. In this study, we systematically introduce asymmetry in migration across various metapopulation structures and determine its effect on fixation probability, focusing mainly on the rare-migration regime. We find that asymmetric migration predominantly leads to suppressors of selection (SoS) and amplifiers of selection (AoS): SoS are networks that have a higher fixation probability for deleterious mutants and a lower fixation probability for beneficial mutants, whereas AoS networks have a lower fixation probability for deleterious mutants and a higher fixation probability for beneficial mutants compared to the fixation probability for symmetric migration. In degree-homogeneous metapopulation structures, asymmetric migration typically leads to SoS. In contrast, asymmetric migration in degree-inhomogeneous metapopulation structures can yield comparable proportions of SoS and AoS. Furthermore, the strongest AoS have migration biased towards highly connected demes, whereas the strongest SoS have migration biased away from them. Beyond the regime of rare-migrations, the strongest AoS and SoS respond differently to the increase in migration frequency. Under frequent migrations, the SoS suppress even more, while AoS maintain fixation probability close to that of symmetric migration. Our findings showcase the effect of asymmetric migration on fixation probability and can inform decisions in experimental setups and predict the evolutionary outcomes for fragmented populations.

## 1 Introduction

Traditionally, models of evolution assume – for simplicity – infinitely large and well-mixed populations^1^. Large populations allow one to model evolution as a deterministic process. However, real populations are finite sized and are therefore, subject to stochasticity. The effect of stochasticity is more prominent in smaller populations ^2,3^. Additionally, natural populations typically exhibit spatial structure where individuals in close proximity are more likely to interact. Rather than a single, large well-mixed population, such systems are better represented by multiple small well-mixed populations that are connected by migration routes, i.e., a metapopulation ^4,5^.

The Moran process is a way to model the evolution of a finite-sized well-mixed population through stochastic birth and death events ^6^. In this process, evolution proceeds through selecting an individual for birth with probability proportional to its fitness, i.e., fecundity selection, and replacing a random individual in the population with its offspring. Every birth event is coupled to a death event, and therefore, the total size of the population remains constant. Since the process of birth and death is stochastic, it is not guaranteed that the beneficial type takes over the entire population, or gets “fixed” in the population. Instead, the probability that an individual with relative fitness *r* reaches fixation in a population of size *K* is ^2,6^

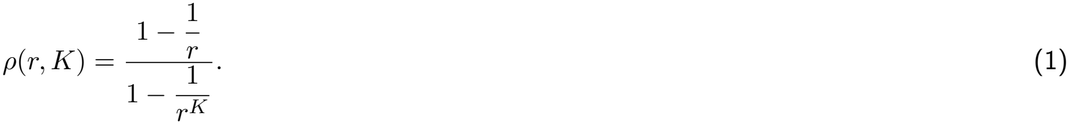

The Moran process assumes a well-mixed population, where the offspring of an individual can replace any other individual in the population. However, in a structured population, not all individuals can replace all other individuals — instead, they can only replace their own neighbors. Evolutionary graph theory (EGT) is a framework to model a structured population as a network of individuals with birth and death interactions restricted to linked individuals ^7–10^. In EGT, when an individual is chosen to give birth, its offspring replaces one of its neighbours. The fixation probability of a mutant now depends not only on its relative fitness, but also on the properties of the network and on the location where the initial mutant arises ^11–13^. For networks where the sum of all the weights of the links incoming to a node (the temperature of a node) is the same for every node, the fixation probability of a mutant is identical to the well-mixed population. This is the isothermal theorem ^2,7^. When this condition is not met, network structures have fixation probabilities that differ from the well-mixed population. Some networks (e.g. the star graph) are better at avoiding fixation of deleterious mutants and simultaneously better at fixing beneficial mutants than a well-mixed population. Such structures are called amplifiers of selection^7,14–17^. On the other hand, some networks promote fixation of deleterious mutants and reduce the fixation probability of beneficial mutants (e.g. the directed line graph). These structures are called suppressors of selection^7,14,18–20^.

In EGT, offspring replace neighbours of their parent, but they do not move further. Thus, EGT is well-suited to describe the population dynamics of immobile species, such as plants and fungi, which produce seeds or spores that disperse through various mechanisms, and that, post-germination, remain immobile for the rest of their lives. Animals, on the other hand, tend to move during their lifetimes. They can migrate to new locations to give birth and/or to settle. For mobile species, a typical EGT approach where every individual occupies a single node with fixed interaction partners may prove insufficient. Mobile species are better described as a collection of subpopulations or demes that are connected by migration, i.e., a metapopulation.

Metapopulations have been studied extensively in the field of ecology, in the context of fragmented habitats ^4,21–23^. But the focus of these studies is usually on extinction and stabilisation of dynamics of the population ^24–27^, and not on the emergence and invasion of a mutant. One of the first studies investigating the fixation probability of a mutant in spatially structured populations is by Maruyama^28^, who found that population structure has no effect on fixation probability. Maruyama implicitly assumed that the number of migrants from deme *i* to deme *j* is the same as from deme *j* to deme *i*, i.e., migration is symmetric between all connected demes. Later on, Nagylaki ^29^ pointed out that fixation probabilities are independent of population structure only if migration does not alter the subpopulation size.

Metapopulations where the total migration into a deme equals total migration out of the deme, for every deme, were later termed circulations ^7,30^. The circulation theorem states that all circulations with a given number of demes, regardless of their exact connectivity, have the same fixation probability as though all demes were connected to all others, i.e., the clique metapopulation structure (Figure 1A), also called the island model. The circulation theorem is a generalisation of the isothermal theorem in EGT. For large deme sizes, the fixation probability converges to a well-mixed population of the same total size ^30^. However, this may not hold when the deme sizes vary in space ^31^, or in time ^32^. Metapopulations with symmetric migration, as explored by Maruyama ^28^, are a subset of circulations since immigration equals emigration for a deme if there is symmetric migration across all its links.

**Figure 1:**
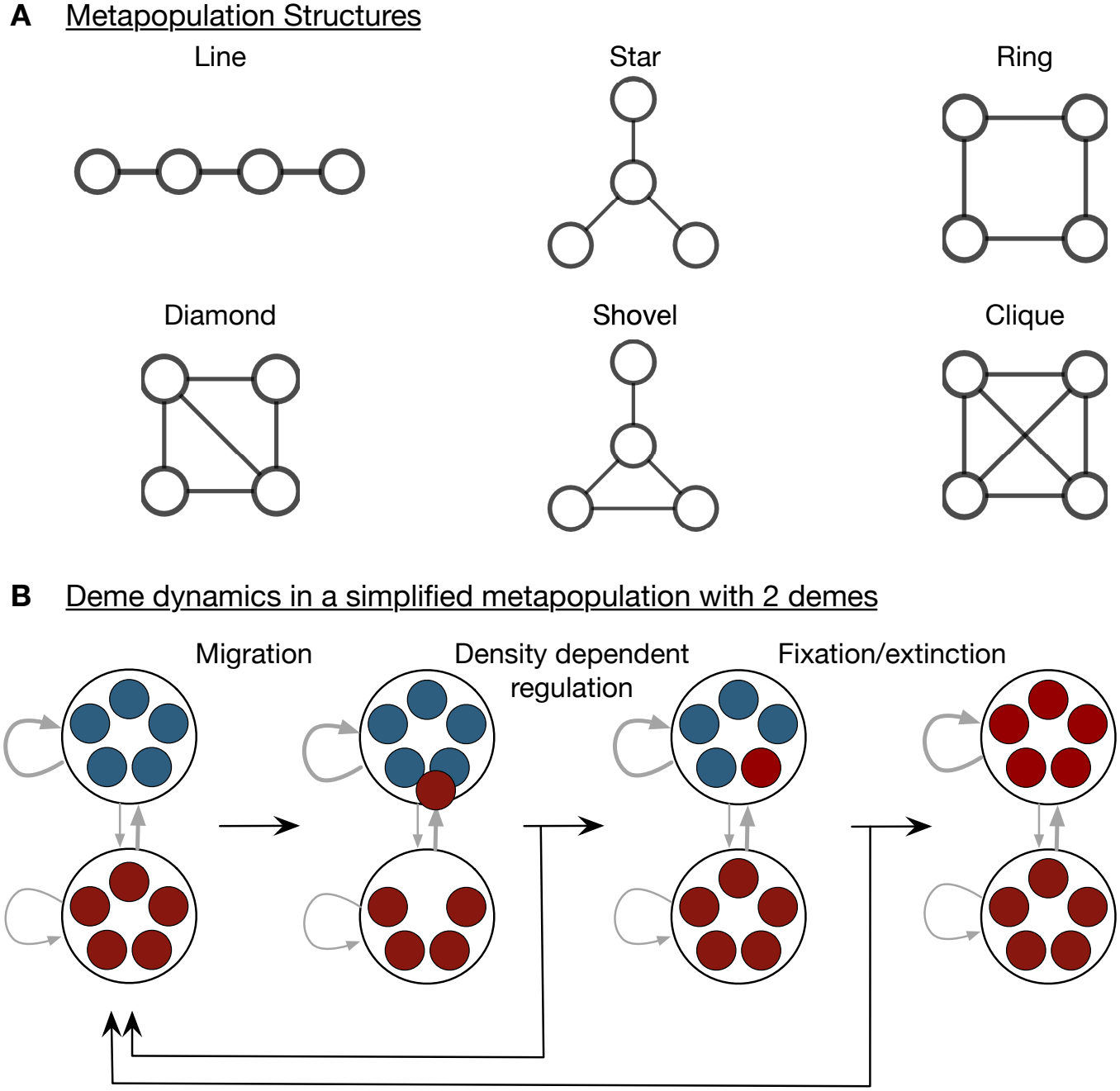
**A. The six connected metapopulation structures with four demes**. These are the line, star, ring, diamond, shovel, and clique structures. Each circle represents a deme and the links between demes represent migratory routes. **B. Steps required to change the state of a two patch metapopulation in the rare migration regime**. Blue circles represent wild-type individuals. Red circles represent mutant individuals with relative fitness of *r*. The grey arrows depicts migration routes and their thickness represents the magnitude of the migration probability that direction, i.e., in this figure, migration is biased from the lower deme to the upper deme. The black arrows represent different events in the dynamics of the metapopulation: migration, regulation of deme size, and fixation or extinction of the migrant.

Migration and fecundity have often been studied as coupled processes where individuals migrate at their birth ^31,33,34^ (for a systematic list of update mechanisms, see Ref. ^35^). However, it is known that a mutant with the same fecundity as the wild-type but a greater tendency to migrate, has a higher fixation probability^36^. Therefore, migration and fecundity have independent effects on evolution ^37^ and may even be linked in complex ways ^38^. In some species like birds and salmon, migration occurs specifically to reach breeding sites, and thus, fecundity relies on the ability to migrate^39,40^. In other species like baboons and chimpanzees, the individuals of a single sex migrate at puberty, reducing inbreeding depression. But migration is a costly behaviour, and it can also be in a direct tradeoff with fecundity ^38,41^. In summary, although both migration and fecundity promote the spread of a type, they often interact in complex ways. This sets the motivation to examine migration and fecundity as independent processes. Additionally, migration uncoupled from reproduction is suitable for microbial experiments to study the role of spatial structure on evolutionary dynamics ^42–46^.

From Ref. ^29^, we know that metapopulation structure can affect fixation probabilities when the metapopulation is not a circulation. The effect of asymmetric migration may vary with the metapopulation structure. Accordingly, there are studies investigating the effect of specific asymmetric migration patterns in certain structures. For example, asymmetrically migrating towards the central deme in a star structured metapopulation (Figure 1) amplifies selection, while asymmetrically migrating away from the central deme suppresses selection^30^. In addition, Ref.^30^ also studies the effect of asymmetric migration in a particular direction throughout the ring and line structured metapopulations. They find that clockwise (or anticlockwise) asymmetric migration with the same intensity in ring structured metapopulations does not affect the fixation probabilities (since the network remains a circulation) but in line structured metapopulations, asymmetric migration biased in one direction leads to suppression of selection.

These specific cases of asymmetric migration illustrate how asymmetric migration can shape the fixation probability. However, their specific ways of introducing asymmetry in migration, limits their observations to these specific cases, and may not be representative of the general effect of asymmetric migration. In this study, we start to fill this gap by systematically constructing various migration networks for the metapopulation structures with four demes, namely – line, star, ring, diamond, shovel, and clique (Figure 1A). Each deme is a small well-mixed population, and is represented as a node in a network. Migration between demes is independent of the fecundity of individuals. We work with three levels of asymmetry in migration: weak, intermediate, and strong, and examine their effects on the fixation probability in different structures. These metapopulation structures can be imagined as a landscape with four connected lakes. Each lake contains a small population. When all lakes are on the same altitude, the flow between the connected lakes is symmetric. However, when some lakes are at higher altitudes than others, the flow would be biased toward lower-altitude lakes. The magnitude of bias in the flow would depend on the difference in altitudes between the connected demes.

We find that introducing any level of migration asymmetry suppresses selection in the ring and clique metapopulation structures. For the other metapopulation structures, weak migration asymmetry leads to approximately equal numbers of suppressors and amplifiers of selection. As the asymmetry in migration increases, the number of suppressors of selection also increases. We also find common migration patterns among the strongest amplifiers and suppressors of selection across different metapopulation structures. The strongest amplifiers of selection have migration biased towards demes with many neighboring demes, while the strongest suppressors of selection have migration biased away from them.

## 2 Model

We consider the six possible connected metapopulation structures, each with four demes: the line, star, ring, diamond, shovel, and clique (Figure 1A)^47^. The ring and the clique are called degree homogeneous metapopulation structures, since every deme in these structures has the same number of neighbouring demes. In contrast, the other metapopulation structures are degree inhomogeneous. Each deme has a carrying capacity of *K* individuals. The links between demes represent migratory routes.

The Moran process is a way to model the evolution of a population with stochastic birth and death events ^6^. We start by picking a random deme to undergo a Birth-death update step. In a Birth-death update step, an individual is selected for birth based on its fitness ^35^. Thus, in our model, fitness is realised as the fertility or the probability of an individual to give birth. The selected individual gives birth to an identical offspring. This is followed by the death of a random individual in the deme to maintain the local population size of *K* individuals.

For each metapopulation structure, we construct migration networks by defining the migration matrices M’s. The elements M_*ij*_ represent the probability of a migration event from deme *i* to deme *j*, when deme *i* is randomly picked for emigration. Demes that are not connected in the metapopulation structure have M_*ij*_ = 0. In the simplest case, the value of all M_*ij*_’s would be determined by the number of demes connected to the focal deme, i.e., the migration probabilities out of a deme *i* would be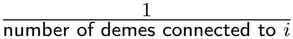 . However, this curtails the flexibility in setting the values of M_*ij*_. To allow for modulating the M_*ij*_ values, we include migration to the same deme (self-loops)^48^, i.e., M_*ii*_ ≠ 0. Biologically, migrating on a self-loop would amount to a migrating individual ending up in the same deme, or a failed migration attempt. We set M_*ij*_’s based on the level of migration asymmetry, as described in the subsequent paragraphs, and then obtain the probability of migrating on a self-loop using the relation, M_*ii*_ = 1 − ∑ _*j*≠ *i*_ M_*ij*_.

If M_*ij*_ = M_*ji*_, then migration from deme *i* to deme *j* is as likely as migration from deme *j* to deme *i*, i.e., migration is symmetric between the demes *i* and *j*. If M_*ij*_ = M_*ji*_ for all pairs of demes, M is a symmetric migration network. If M_*ij*_ *>* M_*ji*_, then individuals would be more likely to migrate from deme *i* to deme *j* than from deme *j* to deme *i*. The resulting migration network would be asymmetric. The migration bias between any two demes *i* and *j* is ^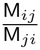^ . We consider four levels of migration asymmetry: symmetric migration (no asymmetry), weak asymmetry, intermediate asymmetry, and strong asymmetry.

For simplicity, we sample three values for M_*ij*_ to model asymmetry. Specifically, for a metapopulation structure with *l* unidirectional links, we generate 3^*l*^ individual migration networks, M. Out of these, ^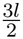^ are networks with symmetric migration across all connected demes. For example, the ring metapopulation structure with 4 demes has 8 unidirectional links. Therefore, the number of migration networks generated for a weak level of migration asymmetry is 3^8^ = 6561, and of these 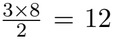 are symmetric migration networks. For the remaining migration networks, there is at least one pair of demes for which migration is biased. For weak asymmetry, we set values for M_*ij*_ with *j* ≠ *i* from {0.095, 0.1, 0.105}. In weak asymmetry, the maximum value of migration bias is 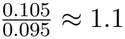 . For the intermediate asymmetry, values for M_*ij*_ are taken from the set {0.05, 0.1, 0.2}. The maximum value of migration bias in intermediate symmetry level is therefore, ^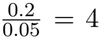^ . For the strong asymmetry case, we change the middle value from 0.1 to 0.01 and construct migration matrices using the set {0.001, 0.01, 0.1} so that the maximum value of migration bias is 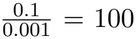 . This change in the middle value allows us to explore a high value of migration bias (=100).

Population dynamics often depends on the population size. Unlike coupled Birth-death events, asymmetric migration does not conserve deme population sizes. In a migration step, a deme, say *i*, is randomly picked for emigration. An individual from deme *i* migrates to deme *j* with probability M_*ij*_. The choice of the individual emigrating from deme *i* is independent of fitness. After migration from deme *i* to deme *j*(≠ *i*), the population size of deme *j* increases to *K* + 1 individuals, and that of deme *i* decreases to *K*− 1 individuals. Such perturbations in deme sizes are compensated by density dependent population dynamics within demes. In a Birth-death step, if the size of the chosen deme is less than *K* (as in deme *i* in the example considered), an individual is selected for Birth based on fecundity, with no subsequent death. If the chosen deme has more than *K* individuals (as in deme *j* in the example considered), the deme undergoes a random death. This brings the deme size back to *K* individuals.

In the rare migration regime, migration is so rare that the fixation and extinction dynamics within a deme are never interrupted by migration ^30,35^. Thus, prior to a migration event, all demes are monomorphic. Before a migration event occurs, an entire deme *i* can be described as “fixed with wild-types”, or “fixed with mutants”. We denote wild-type demes with index 0 and mutant-type demes with index 1. The state of the metapopulation *α* can be represented by a vector of binary digits where each digit *α*_*k*_ represents the type fixed in the *k*^*th*^ deme. State *α* can take any element in the set{ (0, 0, 0, 0), (0, 0, 0, 1), …, (1, 1, 1, 0), (1, 1, 1, 1)} . For example, the state (0, 0, 0, 1) would represent a metapopulation where the first three demes are fixed with wild-type individuals, and the fourth deme is fixed with mutants. In the rare migration regime, the fixation dynamics of the metapopulation can be studied using a discrete-time Markov chain.

Change in the state of a deme can occur only if a migrant of a different type immigrates, survives, and fixes in the focal deme. Right after the migration of an individual from deme *i* fixed with mutants, to deme *j* fixed with wild-type individuals, deme *j* would be polymorphic (as shown in Figure 1B). Since deme *j* now has *K* + 1 individuals, the migrant would survive with probability ^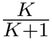^ under density-dependent regulation of deme size, bringing the deme size back to *K*. Having survived, the migrant type may fix in deme *j* by the birth-death dynamics with probability *ρ*(*r, K*). Thus, the overall probability of state transition in the metapopulation due to a migrant from deme *i* fixing in deme *j* is

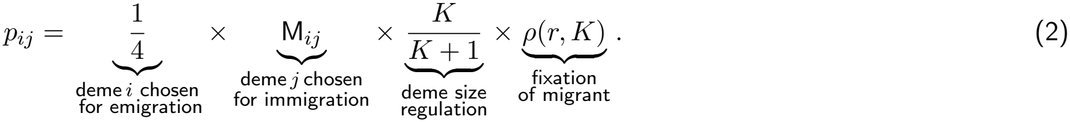

One step of this migration-fixation process can change the state of the metapopulation at only one deme, i.e., the immigration deme *j*. Therefore, a transition from state *α* to a different state *β* can occur only if *α*_*k*_ = *β*_*k*_ for all *k*≠ *j*. We define the transition matrix of the system T, where T_*αβ*_ is the probability of transitioning from state *α* to state *β* in a single migration-fixation step. Then, the transition from *α* to *β* can take place only if migrants of type *β*_*j*_ migrate and fix in deme *j*. If 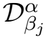 is the subset of demes in state *α* with type *β*_*j*_, the transition probability from state *α* to state *β* is given by

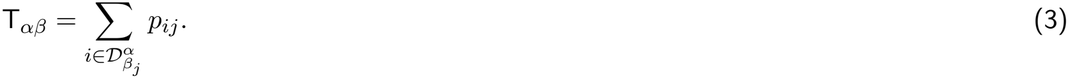

The probability of staying in the same state after a migration-fixation step is T_*α,α*_ = 1 − ∑_*β*≠*α*_ T_*α,β*_ .

Once the transition matrix T is constructed, the fixation probability from any initial state can be obtained by partitioning T into transient and absorbing components and performing further matrix operations ^47,49,50^, as detailed in Appendix Section 6.1. Because mutants arise with equal probability in all demes, we compute the fixation probability for mutants averaged over each of the four demes, denoted *ϕ*(*r*, M). In the rare-migration regime, the fixation probability of a single mutant taking over the entire metapopulation is given by *ρ*(*r, K*)*ϕ*(*r*, M), where *ρ*(*r, K*) captures deme-level fixation. *ρ*(*r, K*) only scales the effect of metapopulation structure and migration asymmetry on the fixation probability *ϕ*(*r*, M). We restrict our analysis to *ϕ*(*r*, M), as our focus is specifically on migration asymmetry between demes and its interaction with metapopulation structure, .

## 3 Symmetric migration

Symmetric migration means that migration is as likely to occur from deme *i* to deme *j* as from deme *j* to deme *i*, i.e., M_*ij*_ = M_*ji*_. Migration networks where this condition is met, are a subset of circulations ^7,30^. Since symmetric migration implies equal flow of migrants between all connected demes, all networks with symmetric migration are circulations. Therefore, all metapopulation structures with symmetric migration have the same fixation probability^28^ (Figure 2A), given by

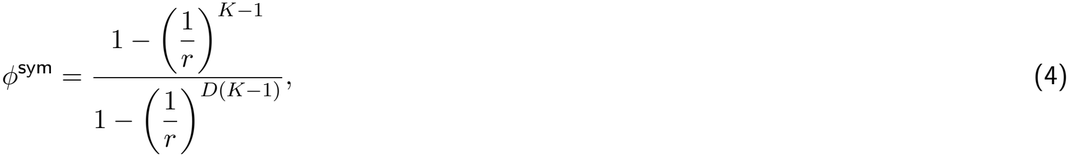

**Figure 2:**
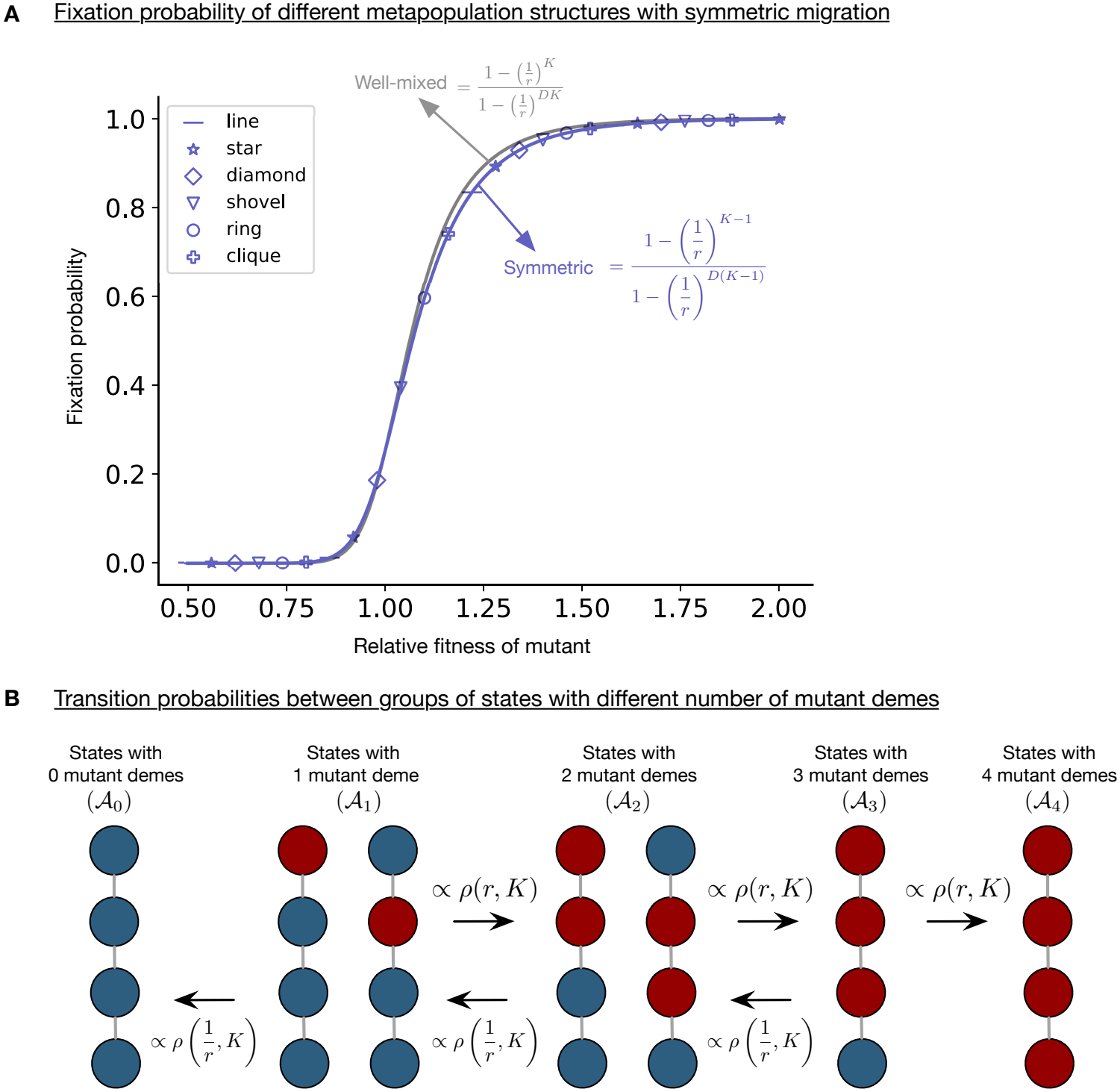
**A. Fixation probability of mutants when migration is symmetric between demes**. Symbols represent the fixation probability of mutants in different metapopulation structures, calculated through numerical analysis. The line labelled ‘symmetric’ is the fixation probability of a metapopulation as in Eq. 4 with *D* = 4 demes, each with *K* = 10 individuals, with symmetric migration between connected demes. The well-mixed line is the fixation probability of a Moran process with the same population size *DK* = 40 and the same number of initial mutants (=10). All network structures have the same fixation probability when migration is symmetric across links. **B. Transitions between states with different number of mutant demes** for the line metapopulation structure. Every circle in this plot represents a deme fixed either with mutants (shown in red), or with wild-type individuals (shown in blue). The states of the line metapopulation structure have been grouped by the number of mutant demes in them –note that configurations where e.g. a wild type deme is situated between two mutant demes cannot arise from a single muant. The arrows from a group of states A_*x*_ represent the probability of transitioning from a state *α* ∈ A_*x*_ to other states. In one migration-fixation step, the number of mutant demes can change only by 1 to either A_*x*+1_ or to A_*x*−1_. Due to symmetric migration, the ratio of the probability of increasing the number of mutant demes (moving rightwards in the figure) to decreasing the number of mutant demes (moving leftwards in the figure) is ^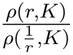^, irrespective of the state of the system.

where *D* is the number of demes in the metapopulation. The initial condition is an arbitrary deme filled with mutants.

A metapopulation with *D* demes, each with *K* individuals, has the same fixation probability as a well-mixed population of a smaller size (equal to *D*(*K* − 1)). For large deme size *K*, any subdivided population has the same fixation probability as an undivided well-mixed population of the same size^30^. The derivation of the fixation probability in a network with symmetric migration is provided in Section 6.2. The intuition behind this derivation is as follows: Let A_*x*_ be the set of states with *x* mutant demes, i.e., 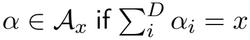 . A change in the state of a metapopulation can only happen across links that connect mutant demes and wild-type demes. Therefore, the probability of transitioning from a state *α* in set A_*x*_ to a state in set A_*x*+1_ is

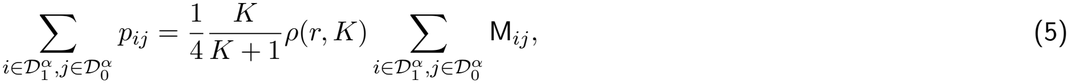

where 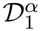 is the set of demes fixed with mutants (denoted by subscript 1) in the metapopulation state *α*. Similarly, the probability to move from *α* to A_*x*−1_ is

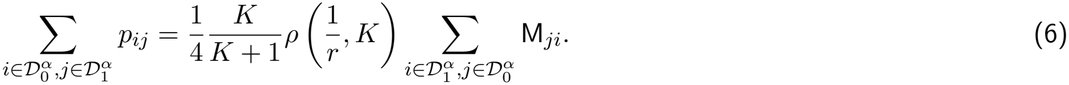

Since M_*ij*_ = M_*ji*_ for all pairs of demes *i* and *j*, the ratio of the probability of increasing to decreasing the number of mutant demes is

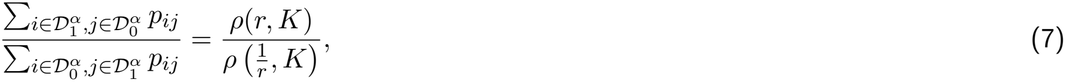

regardless of the state and metapopulation structure (Figure 2B). Therefore, the only thing determining the fixation probability is the number of demes *D*, but not the way they are connected. Since we look at metapopulation structures made up of the same number of demes, all structures have the same fixation probability (Figure 2A).

## 4 Asymmetric migration

In this section, we relax the assumption of symmetric migration by changing the migration probabilities between connected demes ^29^. We take up three levels of migration asymmetry: weak, intermediate, and strong. For each level, we consider three values for every M_*ij*_ between connected demes as described in Section 2. The migration bias between any two connected demes *i* and *j* is ^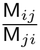^ . The values selected for the weak level of migration asymmetry, M_*ij*_ ∈ {0.095, 0.1, 0.105 }, are such that the maximum migration bias in this level is ≈ 1.1. Similarly, for intermediate migration asymmetry, M_*ij*_ ∈ {0.05, 0.1, 0.2 }, and the maximum migration bias is 4. For strong migration asymmetry, M_*ij*_ ∈ {0.001, 0.01, 0.1}, and the maximum migration bias is 100. For a given metapopulation structure with *l* unidirectional links, we generate 3^*l*^ networks per level of migration asymmetry. Having generated these networks, we compute the fixation probability for mutants with relative fitnesses *r* ∈ [0.5, 2] at intervals of 0.05 (using the method described in Appendix Section 6.1). We then compute the difference in fixation probabilities for each migration network relative to symmetric migration. The differences in fixation probability *ϕ*^sym^ profiles across *r* for all the networks of the star structure are shown in Figure A1. In this multitude of fixation probability profiles, we look for the following ones:

1. Circulations: Networks in which the migrant inflow is balanced out by the migrant outflow for every deme are called circulations. All such networks have the same fixation probability for a mutant for a given number of demes ^7,29,30^. Networks with symmetric migration are a subset of circulations.

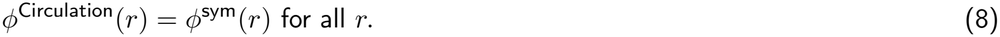
2. Suppressor of selection (SoS): Networks that increase the fixation probability of deleterious mutants and decrease that of beneficial mutants as compared to structures with symmetric migration. A SoS satisfies,

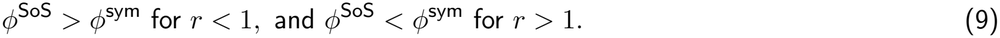

Additionally, we define the strongest SoS as the one with the largest sum of absolute differences in fixation probability relative to symmetric migration.
3. Near neutrality only suppressor of selection (SoS^*^): Near neutrality, these networks reduce the fixation probability of beneficial mutants and increase that of deleterious mutants. Outside the near neutral region, SoS^*^ amplifies selection for some fitness values. We define the near neutrality window to be *r* ∈ [1 − *δ*, 1 + *δ*]. A SoS^*^ satisfies,

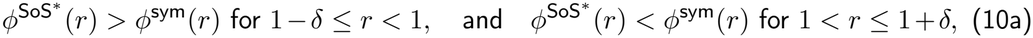

together with at least one of the following conditions,

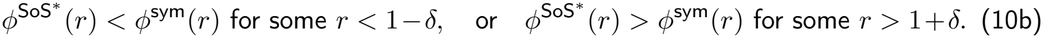

We define the strongest SoS^*^ as the network with the smallest slope in difference in fixation probability compared to the symmetric case near neutrality.
4. Amplifier of selection (AoS): Networks that reduce the fixation probability of deleterious mutants and increase that of beneficial mutants. An AoS satisfies,

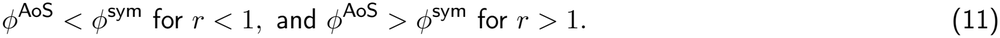

We define the strongest AoS as the one with the largest sum of absolute differences in fixation probability relative to symmetric migration.
5. Near neutrality only amplifiers of selection (AoS^*^): In the near neutrality window [1 − *δ*, 1 + *δ*], these networks increase the fixation probability of beneficial mutants and decrease that of deleterious mutants. Outside the near neutral region, AoS^*^ suppresses selection for some fitness values. An AoS^*^ satisfies,

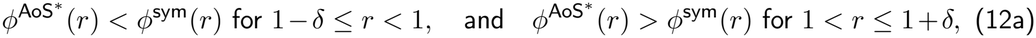

together with at least one of the following conditions,

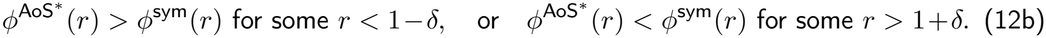

We define the strongest AoS^*^ as the one with the largest slope in difference in fixation probability to the symmetric case near neutrality.
6. Suppressor of fixation (SoF): Networks that reduce the fixation probability of all mutants (except for a neutral mutant), irrespective of whether beneficial or deleterious.

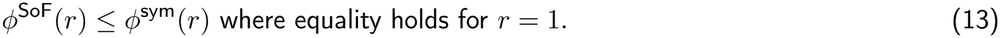
7. Amplifier of fixation (AoF): Networks that increase the fixation probability of all mutants, irrespective of whether it is beneficial or deleterious.

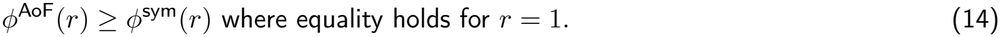

An illustration of these profiles can be found in the schematic in Figure 3. We set *δ* = 0.05 throughout the main text. We show the distribution of fixation probability profiles for alternative *δ* in Figure A2. The distribution of fixation probability profiles is robust to lower values of *δ*, but not to higher *δ*, where the number of AoS* and SoS* decreases, and that of ‘others’ increases. Therefore, a large *δ* would be unsuitable for our categorisation of fixation probability profiles. Hence, we choose *δ* = 0.05.

**Figure 3:**
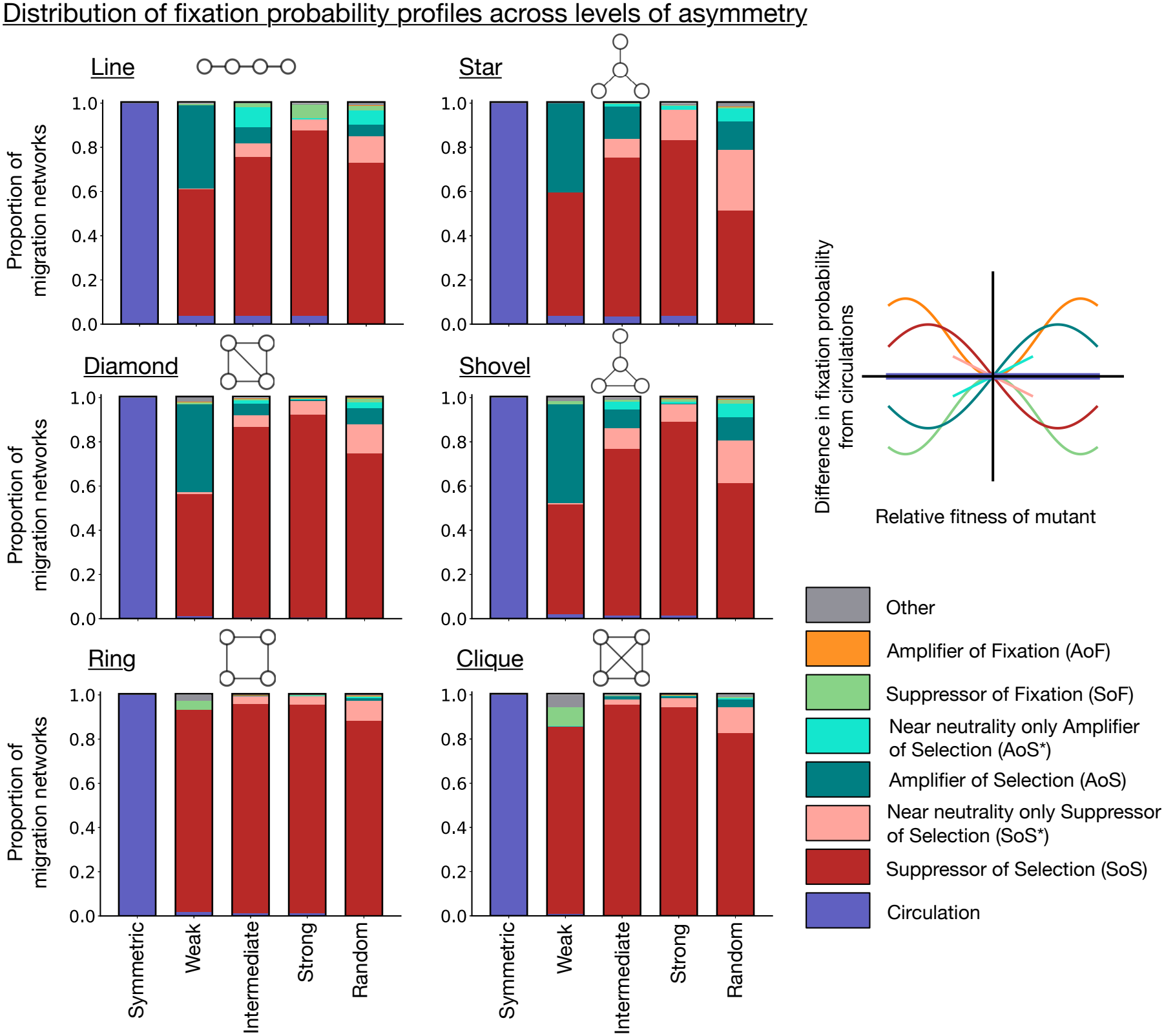
Proportion of different fixation probability profiles for different metapopulation structures across levels of migration asymmetry. Each panel corresponds to a single metapopulation structure, and each bar represents one level of migration asymmetry within that structure. The colors represent different fixation probability profiles as depicted in the schematic on the right. Under symmetric migration, all networks have the same fixation probability since they are circulations (Figure 2). Introducing any level of asymmetry leads to a large number of SoS. The proportion of SoS is especially high in degree homogeneous metapopulation structures – ring and clique. For other networks, introducing weak asymmetry in migration leads to AoS and SoS in almost equal proportions. As the level of migration asymmetry increases, the proportion of SoS also increases. Similarly, for randomly generated migration networks, we find more SOS for degree-homogeneous metapopulation structures than for degree-inhomogeneous metapopulation structures.

### 4.1 Distribution of fixation probability profiles with asymmetric migration

Figure 3 shows the proportions of the fixation probability profiles of the networks with varying levels of asymmetric migration for each metapopulation structure. The first bar in each subplot is for symmetric migration. With symmetric migration, all networks are circulations. We introduce weak migration asymmetry by taking M_*ij*_ ∈ {0.095, 0.1, 0.105 }, such that the maximum migration bias is ≈ 1.1 fold. With weak migration asymmetry, the fraction of circulations decreases drastically because there are few networks where the migrant inflow is exactly balanced by the migrant outflow for every deme (Figure 3), including the ^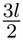^ networks with symmetric migration. Metapopulation structures which are closed paths (i.e., ring), or have closed paths or cycles in them (i.e., diamond, shovel, and clique) have more circulations than the ^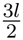^ symmetric migration networks. These circulations with asymmetric migration arise because the asymmetric inflow of migrants from a neighbouring deme in the cycle to the focal deme, can be balanced out by the asymmetric outflow of migrants from the focal deme to the other neighbouring deme in the cycle, thereby fulfilling the requirements of a circulation (this is the asymmetric migration in ring considered in Ref.^30^).

The fixation probability for all migration networks of the star metapopulation structure under different migration asymmetry levels are shown in Figure A A1. There is a minimal difference in the fixation probabilities of migration networks with weak migration asymmetry from symmetric migration (of the order of 10^−3^). We classify these networks based on their fixation probability profiles for different metapopulation structures (Figure 3). We find a stark difference between degree homogeneous structures (ring and clique), and degree inhomogeneous structures (line, star, diamond, and shovel).

The migration networks in degree homogeneous structures are almost exclusively SoS and a few SoF. There are no AoS. In degree inhomogeneous structures, the migration networks are AoS and SoS in approximately equal proportions. Thus, degree homogeneous metapopulation structures are affected differently by weak migration asymmetry, as compared to degree inhomogeneous metapopulation structures.

Next, we increase the migration asymmetry to intermediate values by taking M_*ij*_ ∈ {0.05, 0.1, 0.2}, where the maximum migration bias can be 4-fold. With intermediate migration asymmetry, the order of magnitude of difference in fixation probabilities of the migration networks from symmetric migration becomes 10^−2^ (Figure A1), about 10 times that in the weak level. For all metapopulation structures, the fraction of migration networks that are SoS increases from weak to intermediate level of migration asymmetry (Figure 3). For degree homogeneous structures, the number of SoF decreases, and some AoS appear in this level. For degree inhomogeneous structures, the fraction of AoS decreases, while that of AoS^*^ and SoS^*^ increases.

When the level of migration asymmetry is increased further, such that migration bias can be as high as 100-fold (by taking M_*ij*_ ∈ {0.001, 0.01, 0.1 } ), the difference in fixation probabilities of migration networks from symmetric migration increases to be of the order of 10^−1^ (Figure A1). The distribution of fixation probability profiles for migration networks of all metapopulation structures look similar to each other: most migration networks are SoS, with the notable exception of the line metapopulation structure, which has a considerable fraction of SoF as well (Figure 3).

Next, in order to move beyond our choice of discretized values for M_*ij*_, we generate random migration matrices by picking M_*ij*_ from the interval [0, 1] at random with uniform probability. Once all M_*ij*_ with *i≠ j* are picked randomly, we check if the total emigration probability for every deme *i*, ∑_*j*≠*i*_ M_*ij*_ ≤ 1. If the generated M does not fulfill this criterion, it is discarded and another M is generated randomly. When the randomly generated migration matrix fulfills this criterion, the self-migration probability is set to M_*ii*_ = 1 − ∑_*j*_ M_*ij*_. The distribution of fixation probability profiles for 1000 randomly generated M is shown in the ‘Random’ bar of the respective metapopulation structures in Figure 3. The randomly generated migration networks contain no circulations, underscoring how rare exact circulations are. In line with the results for specific levels of migration asymmetry, SoS are the most abundant fixation probability profile for the randomly generated M’s. Moreover, the proportion of SoS in the randomly generated M’s is higher for the degree-homogeneous metapopulation structures, ring and clique, than for degree-inhomogeneous metapopulation structures.

### 4.2 Strongest suppressors and amplifiers of selection

Across the range of migration asymmetries applied to several metapopulation structures, SoS and AoS are ubiquitous (Figure 3). We look further into the strongest SoS and AoS for each metapopulation structure (Figure 4). A common observation in the strongest SoS across different migration asymmetry levels is that all the asymmetric links have the maximum possible migration bias in that level (equals 1.1, 4, and 100 for weak, intermediate, and strong migration asymmetry levels, respectively). The strongest SoS in degree inhomogeneous metapopulation structures have migration biased away from demes with more neighbours or hubs, in weak and intermediate levels of migration asymmetry (Figure 4). Thus, in the strongest SoS, one of the hubs acts as the source of migrants. With strong asymmetry in migration, the migration pattern that generates the strongest suppression is different, as a low-degree deme now becomes the main source of migrants. As a robustness test of these results, with a logarithmic fitness range *r*∈ [0.1, 10], the strongest SoS have migration biased toward migrating from high-degree demes to low-degree demes (Figure A3). However, upon reducing the fitness range to *r* ∈ [0.9, 1.1], this does not always remain true. No clear migration patterns were identified for the strongest SoS for the degree-homogenous migration structures.

**Figure 4:**
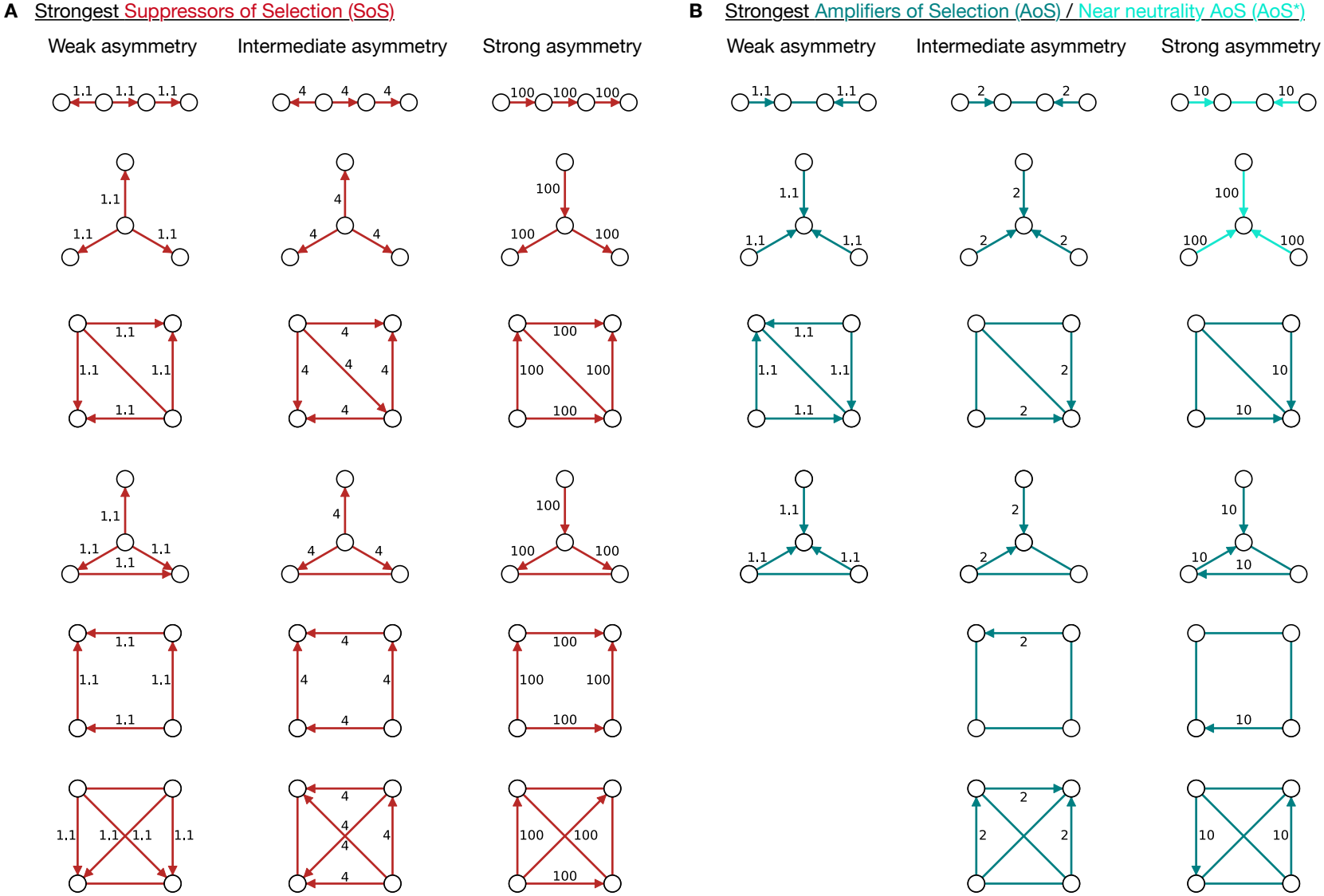
Strongest SoS and AoS (or AoS* when there are no AoS) migration networks for different metapopulation structures. The undirected links represent symmetric migration while the arrows represent asymmetric migration in a particular direction. The labels on the arrows are the factor by which migration is biased in that direction, i.e., the label on an arrow from deme *i* to deme *j* is ^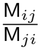^ . **A. Strongest SoS under different levels of migration asymmetry**. For the strongest SoS’s in weak and intermediate asymmetry, migration is biased away from high degree nodes. For ring and clique where there is no variation in the degree of nodes, the best SoS are those where one of the nodes is the main sources of migrants, i.e., migration is biased away from them. For all strongest SoS’s in strong asymmetry, one low degree node acts as the main source of migrants. **B. Strongest AoS (or AoS* when there is no AoS) under different levels of migration asymmetry**. Under weak migration asymmetry, there are no AoS or AoS* for ring and clique structures. Similarly, there are no AoS for line and star structures under strong migration asymmetry, however, they do have AoS*. For all levels of migration asymmetry, the strongest AoS have migration biased towards the node with the highest degree. When there is no such node, i.e. in ring and clique, there is no universal pattern in migration.

Unlike the strongest SoS, the strongest AoS do not always have migration biased to the maximum possible value in a migration asymmetry level (Figure 4). For instance, in intermediate migration asymmetry where the maximum migration bias is 4, the strongest AoS for line metapopulation structure has asymmetric links biased by a factor of 2. There are no migration networks in degree homogeneous structures that are AoS or AoS^*^ in weak migration asymmetry. In intermediate and strong level of asymmetry, the strongest AoS for degree homogeneous structures do not follow any evident migration pattern. The strongest AoS (or AoS^*^ when there is no AoS) of degree inhomogeneous structures have migration biased towards the hubs. Even for alternative definitions of the mutant fitness range, such as the logarithmic scale *r* ∈ [0.1, 10], or weak selection *r*∈ [0.9, 1.1], the strongest AoS have migration biased towards the hub(s) (Figure A3). Note that the strongest SoS in these metapopulation structures have the opposite migration pattern, from hubs to lower degree demes.

### 4.3 Beyond the rare migration regime

When migration is not rare, demes cannot be assumed homogeneous between migration events, because the next migration event may occur during the fixation or extinction of the previous migrant type. Therefore, the state of a deme, *α*_*k*_, can no longer be represented in binary form of 0 (wild-type fixed) or 1 (mutant fixed). Instead, *α*_*k*_ must now contain the number of wild-type, *w*_*k*_, and mutant individuals, *m*_*k*_, in deme *k*. Thus, *α*_*k*_ = (*w*_*k*_, *m*_*k*_), and the state of the metapopulation is ((*w*_1_, *m*_1_), …(*w*_*D*_, *m*_*D*_)), where *D* is the number of demes in the metapopulation.

We introduce the parameter *λ* to denote an individual’s propensity to migrate. When *λ* is so small that migration occurs long after the fixation or extinction within a deme, we recover the rare migration regime. From^51^, we know that the average fixation time within a deme is proportional to *K*^2^.

Therefore, the rare migration regime should be recovered when the total migration rate, *λ ∑*_*i*_(*w*_*i*_ + *m*_*i*_), is less than ^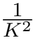^ . Assuming that the deme size fluctuates around *K*, the rare migration regime is recovered by 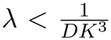 . For our system with *D* = 4 and *K* = 10, this quantity is approximately 2.5 × 10^−4^. For simulations, we work with *λ* = 10^−4^ to recapitulate the rare migration regime.

From a given state, two kinds of transitions can occur in the system: migration between demes and density-dependent birth-death dynamics within a deme. The within-deme dynamics depend on the number of individuals in the deme relative to its carrying capacity, *K*. When a deme is at carrying capacity, i.e., *w*_*k*_ + *m*_*k*_ = *K*, then both birth and death can occur in the deme. Both birth rate and death rate for a wild-type individual are 1. The birth rate for mutants is *r*, while their death rate is 1. Thus, the state of the deme changes at the rates

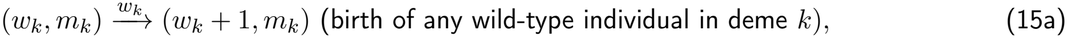

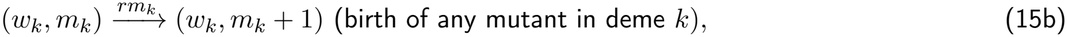

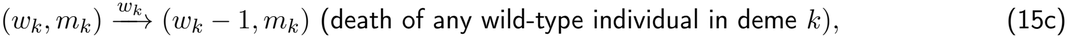

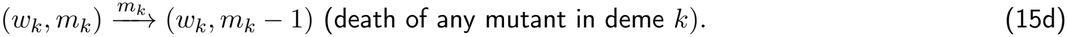

When the deme is underpopulated, *w*_*k*_ + *m*_*k*_ *< K*, only birth events (Eqs. 15a and 15b) occur. Similarly, when a deme is overpopulated, *w*_*k*_ + *m*_*k*_ *> K*, only death events, Eqs 15c and 15d, take place. If a deme is homogeneous and at carrying capacity, we ignore the birth and death events in that deme to speed up the simulation. Note that this does not affect the fixation probability, since checking for homogeneity ensures that absorption has already occurred. Individuals migrate at a rate *λ*. Therefore, the rate of migration of a wild-type individual from deme *i* to deme *j* is

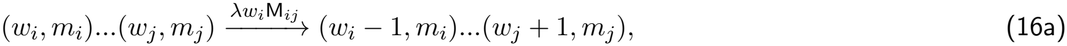

while that of a mutant is,

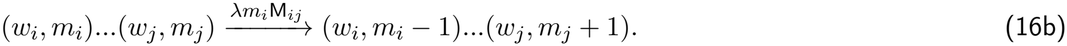

We construct a Gillespie simulation using the rate equations, Eq. 15 and Eq. 16. Figure A4 shows a single run of the simulation for different values of *λ* for the strongest SoS for the line metapopulation structure.

Figure 5 shows the fixation probability for different values of *λ* for the strongest SoS and AoS under strong migration asymmetry. For comparison, each panel also shows the fixation probability for the corresponding metapopulation structure with symmetric migration. When migration is symmetric, the fixation probability of a mutant remains the same, even for frequent migration^52^ (Figure 5 purple scatter plots). Under frequent migration, metapopulation structures suppress selection^52^ (unless there is environmental heterogeneity ^53^). In Ref. ^52^ demes evolve through a serial dilution process and hence, undergo large fluctuations. We find that similar results hold true even in our setup where deme sizes fluctuate less.

**Figure 5:**
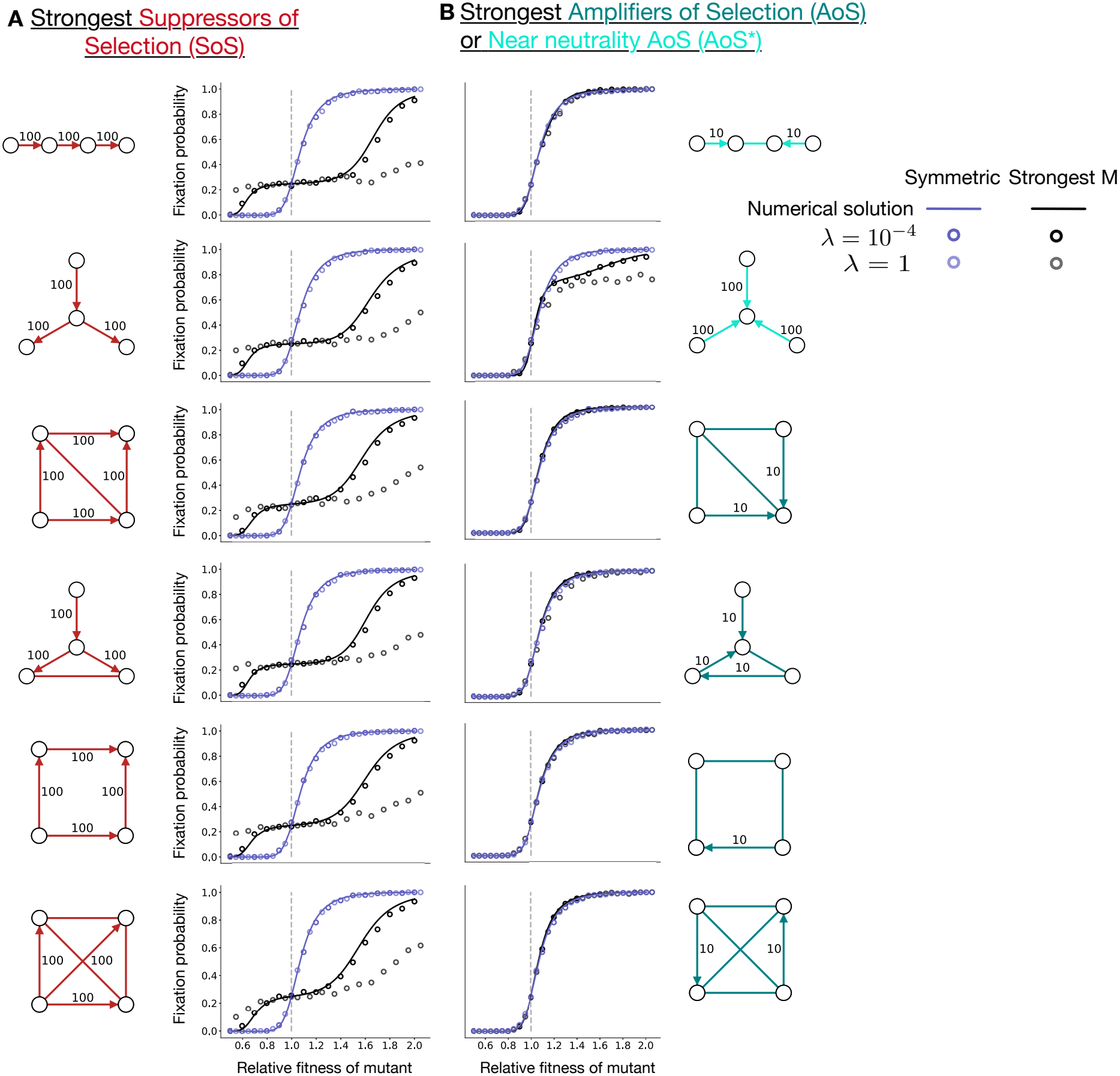
Fixation probability under frequent migration for strongest suppressors and amplifiers of selection under strong migration asymmetry. Each panel contains the analytical (solid black line) and simulation-based (gray scatter plots; lighter shade denotes higher value of *λ*) fixation probability versus relative fitness of mutant plots for the migration network shown beside it. The simulation-based fixation probability values are averaged over 1000 replicates. For comparison, each panel also contains the analytical (solid purple line) and simulation-based (purple scatter plots; lighter shade denoting higher *λ*) fixation probability for the same metapopulation structure under symmetric migration. When migration is symmetric, then the fixation probability is unaffected by *λ*. **A. Strongest SoS in strong migration asymmetry**. Under frequent migration, these migration networks further increase the fixation probability of deleterious mutants, and decrease that of beneficial mutants, i.e., these networks suppress selection even more than in the rare migration regime. **B. Strongest AoS (or AoS* when there is no AoS) in strong migration asymmetry**. Under frequent migration, the fixation probabilities for these networks remain close to the rare migration values. Thus, AoS are more resilient to frequent migration than SoS.

The strongest AoS become SoS under frequent migration. However, the values of fixation probability for the strongest AoS remain close to that in rare migration. This is in contrast to the strongest SoS, where the fixation probability for beneficial mutants decreases even further, and that of deleterious mutants increases from that in rare migration. This suggests that AoS are more resilient to frequent migration than SoS.

## 5 Discussion

We explore the effect of migration on the fixation probability of mutants in the line, star, ring, diamond, shovel, and clique metapopulation structures (Figure 1A). Many previous approaches assessing the effects of migration ^28,54^ assume that migration between connected demes is symmetric, i.e., the number of migrants from deme *i* to deme *j* equals that from deme *j* to deme *i*. Under the assumption of symmetric migration, the metapopulation structure does not affect the fixation probabilities^28,30^ as shown in Figure 2A. If the deme sizes are large enough, the fixation probability approaches that of a single well-mixed population initialised with the same number of mutants. However, we do not work within the large-population-size limit, because we are interested in the effects of stochasticity, which are most prominent for small populations. With symmetric migration, all small subdivided populations have the same fixation probability regardless of how the demes are connected. This fixation probability, *ϕ*^sym^, is given in Eq 4 (derivation in Section 6.2). The equality in fixation probability across metapopulation structures occurs because symmetric migration ensures

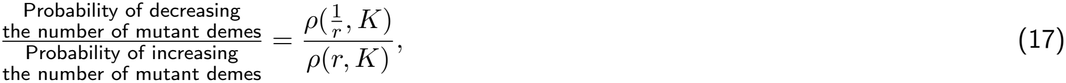

where *ρ*(*r, K*) is the fixation probability of a mutant migrant in a wild-type occupied deme, and 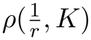 is the fixation probability of a wild-type migrant in a mutant occupied deme. This ratio is independent of the state and structure of the metapopulation when migration is symmetric.

In real populations, however, migration is unlikely to be exactly symmetric. In fact, migration can have different levels of asymmetry, from near-symmetric migration of butterflies between adjacent meadows ^54^, to seasonal migration of birds ^55^, with in-between cases like sex-biased dispersal ^56^. Inspired by the diversity in how migration can play out, we investigate the effects of the different levels of asymmetric migration on the fixation probability of mutants. Asymmetric migration entails that the probability of moving from deme *i* to a connected deme *j*, M_*ij*_, is not the same as for moving from deme *j* to deme *i*, i.e., M_*ij*_≠ M_*ji*_. The migration bias between these two demes is 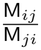 . We investigate three levels of asymmetric migration: weak, intermediate, and strong, with maximum possible migration biases of 1.1, 4, and 100, respectively. We find that the effect of asymmetric migration on the fixation probability depends on the level of asymmetric migration and the degree distribution of the metapopulation structure. Degree homogeneous metapopulation structures, ring and clique, have a high proportion of SoS (suppressors of selection) under all levels of asymmetric migration (Figure 3). These metapopulation structures also have a few AoS (amplifiers of selection) under intermediate and high levels, but not under weak migration asymmetry.

Degree inhomogeneous metapopulation structures – the line, star, diamond, and shovel – show different proportions of SoS under different levels of asymmetric migration. Under weak migration asymmetry, the proportion of SoS is about 50%. The proportion of SoS increases with the level of migration asymmetry. Under strong migration asymmetry, the proportion of SoS is similar to that of degree homogeneous structures (except for the line metapopulation structure) (Figure 3). In weak and intermediate migration asymmetry levels, these metapopulation structures have a high proportion of AoS, and the strongest AoS have migration biased from demes with less neighbours to demes with more neighbours. Thus, in general, the amplification of selection is highest when the demes with more neighbouring demes or hubs are sinks for migrants (Figure 4B). A star population with one individual at every node (as in EGT) also acts as an AoS. Since there are more leaf nodes than the hub node, the leaves get selected more often for birth than the hub by virtue of numbers. Subsequently, the hub gets selected for death, leading to a directionality in the birth-death interactions from the leaves to the hub ^30^-akin to the migration pattern found in the strongest AoS for star shown in Figure 4. The opposite pattern, where the hub is the source of migrants, leads to the strongest SoS under weak and intermediate levels of migration asymmetry (Figure 4A). Under strong migration asymmetry, however, the strongest SoS migration networks are those where demes with less neighbours, instead of a deme with more neighbours, acts as the source of migrants.

In this study, we consider metapopulation structures with only four demes, which have a limited variation in degree distributions among possible structures. However, analyzing metapopulations with a small number of demes allows for an exhaustive exploration of the system. The number of possible migration networks increases rapidly with the number of demes ^57,58^. The extension of metapopulation structures to higher numbers of demes will be the subject of future work.

There is a substantial disparity in how degree homogeneous (ring and clique) and degree inhomogeneous (line, star, diamond, and shovel) metapopulation structures respond to different levels of migration asymmetry. For degree homogeneous structures, any level of migration asymmetry leads mostly to SoS. However, for degree inhomogeneous structures the proportion of SoS is low at weak migration asymmetry, and increases with increasing migration asymmetry. This result is especially striking considering that the diamond metapopulation structure is just a single link away from both ring and clique metapopulation structures, and yet, shows a very different distribution of fixation probability profiles from either of them – a similar effect has been observed for fixation times in EGT for the diamond network ^47^. Most studies of population structure assume ring (stepping stone model) and clique (island model) metapopulation structures^37,59–61^. Our results show that these degree homogeneous metapopulation structures are special cases and should not be considered representative metapopulation structures when studying fixation dynamics.

The rare migration approach could also apply to species that undergo rapid growth or migrate infrequently. However, in a real population, it is also possible that a consecutive migration event could occur while the absorption dynamics of the previous migrant is ongoing. Having explored the fixation probabilities in the rare-migration regime, we increased the rate of migration by introducing the parameter *λ*. It modulates the frequency of migration in comparison to birth and death dynamics. When an individual migrates frequently (*λ* = 1), we find that the fixation probability on different migration networks changes (Figure 5). Similar to ^52^, even in our system with overlapping generations and no serial dilution, the strongest AoS in the rare migration regime no longer amplify selection when migration is frequent. However, the fixation probability on these migration networks remains close to that in rare migration. In contrast, the strongest SoS suppress selection even more under frequent migration. Therefore, AoS migration networks seem to be more resilient to frequent migration than SoS.

Frequent migration offers a way not only to move closer to real populations, but also to make our theory testable through experiments. Experimental pipelines to estimate fixation probabilities have begun to emerge in well-mixed microbial populations ^62–64^. These pipelines can be adapted to include asymmetric migration among individual populations or demes, specifically during the formation of what we identify as the strongest AoS and SoS networks. The fixation probability of a mutant in these migration networks could be compared to that in symmetric migration. Our results would predict that the fixation probability in the strongest AoS migration networks would be similar to that in symmetric migration, while the strongest SoS should suppress selection.

Overall, this study provides insight into how asymmetric migration affects the fixation probability. While previous results in EGT show that most small random graphs are amplifiers of selection, we show that a random migration pattern can be an SoS or an AoS with similar likelihood depending on the level of migration asymmetry and degree distribution of the metapopulation structure. Therefore, results from models with one-node-one-individual do not generally carry over to metapopulation models. Ref. ^30,35^ have begun investigating the mapping between one-node-one-individual and metapopulation models and more work is required in this direction. While our work describes how asymmetric migration can affect the fixation probability, it does not explain why. Future work is needed to understand the exact dependence of fixation probability on migration imbalance, degree, and the fitness of a mutant. The methods used here to compute the fixation probability can also be used to calculate the times to fixation^47,49,65^. Computing fixation times would allow to study the rate of evolution ^66^ for structured metapopulations and compute the window of mutation rates where the fixation process is valid^48^. Besides fixation times, understanding the interplay of mutation and natural selection in metapopulations with asymmetric migration is an important question. For higher mutation rates, mutation-selection balance is a more relevant quantity ^67^, and thus computing mutation-selection-migration balance is also an important future direction. Together with one-node-one-individual results of mutation-selection balance, knowledge of mutation-selection-migration balance would help in understanding adaptation on a fitness landscape^8,68–72^.

To conclude, our findings shed light on evolutionary outcomes in fragmented populations with asymmetric migration.

## 6 Appendix

### 6.1 Calculation of fixation probability

In the rare migration regime, the state of the metapopulation can be described by which type is fixed in each of its demes. If a deme is fixed with wild-type individuals, we denote it by 0, and if it is fixed with mutants, we denote it by 1. Using this, the state of a metapopulation can be described as a vector with binary entries. For example, *α* = (1, 0, 0, 0) denotes a metapopulation with four demes, of which the first is fixed with mutants, while the others are occupied by wild-type individuals. A change in the state of a metapopulation is possible through migration-fixation dynamics, as shown in Figure 1B, and described in Section 2. The transition matrix T contains the probabilities of transitioning from every state to every other state in a single migration-fixation step.

The states of the system can be divided into two categories: transient states Ω_*t*_, and absorbing states Ω_*a*_. A transient state *α* ∈ Ω_*t*_ is a state which can transition to other states, i.e., there is at least one *β* ≠ *α* such that T_*α,β*_ ≠ 0. A transient state has at least one link connecting a pair of demes fixed with different types. Migration followed by fixation from a ‘0’ deme to a ‘1’ deme, or vice versa, may lead to a change in the state of the metapopulation. An absorbing state *α* ∈ Ω_*a*_, is one from which no further transitions are possible, i.e., for *β* ≠ *α*, T_*α,β*_ = 0. This happens when all demes are fixed with the same type of individuals, so further migration cannot change the state of the metapopulation. The absorbing states in our system are (0,0,0,0), and (1,1,1,1).

We arrange the T matrix as

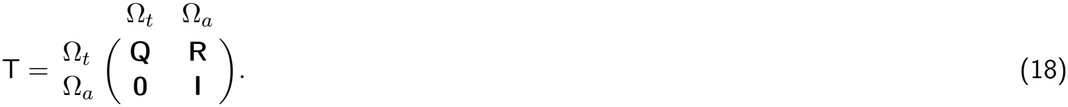

The matrix 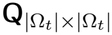 contains the transition probabilities from transient states to other transient states, while 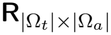 contains the transition probabilities from transient states to absorbing states. Since absorbing states cannot transition to any other state, the second line in equation 18 has only the matrix 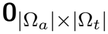 and, and the identity matrix 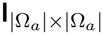 .

According to probability theory^49^, the (*α, β*) element of the matrix **F** = (**I** − **Q**)^−1^ gives the relative amount of time spent in state *β*, after starting from state *α*. The (*β, α*_fix_) element of the **R** matrix is the probability of transitioning from the state *β* to the fixation state *α*_fix_ in a single migration-fixation step. Multiplying the quantities **F**_*α,β*_ and 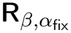 is the probability that fixation occurs through the route *α* → *β* → *α*_fix_.

Therefore, 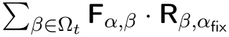 covers all the possible routes to reach *α*_fix_ when starting from state *α*. In other words, the (*α, α*_fix_) element of the matrix **F** · **R** is the probability of reaching the fixation state *α*_fix_, starting from a transient state *α*.

Using this method, we calculate the fixation probability from all transient states. Then, we pick the states with only one mutant deme, i.e., states in A_1_, and average over their fixation probabilities to get *ϕ*(*r, M* ).

### 6.2 Fixation probability with symmetric migration

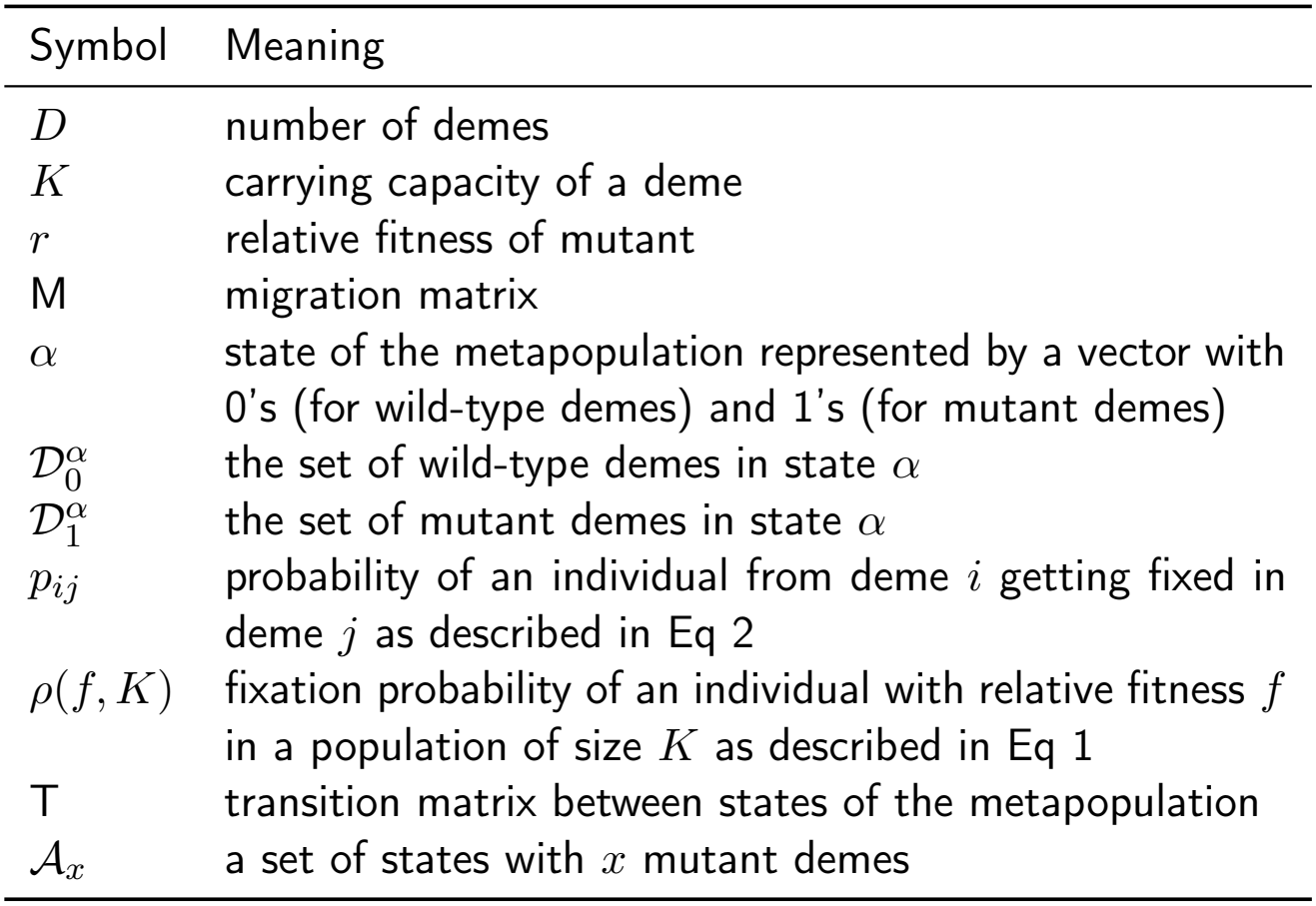

| Symbol | Meaning |
|---|---|
| *D* | number of demes |
| *K* | carrying capacity of a deme |
| *r* | relative fitness of mutant |
| M | migration matrix |
| *α* | state of the metapopulation represented by a vector with 0's (for wild-type demes) and 1's (for mutant demes) |
| 𝒟<sub>0</sub><sup>*α*</sup> | the set of wild-type demes in state *α* |
| 𝒟<sub>1</sub><sup>*α*</sup> | the set of mutant demes in state *α* |
| *p*<sub>*ij*</sub> | probability of an individual from deme *i* getting fixed in deme *j* as described in Eq 2 |
| *ρ*(*f*, *K*) | fixation probability of an individual with relative fitness *f* in a population of size *K* as described in Eq 1 |
| T | transition matrix between states of the metapopulation |
| 𝒜<sub>*x*</sub> | a set of states with *x* mutant demes |

In this section, we derive the fixation probability of mutants in a metapopulation with symmetric migration in the rare migration regime. As explained in Section 2, the state of a metapopulation can be described by the type of individuals fixed in each of its demes. For instance, the state (0,1,0,0) would refer to a metapopulation with four demes, of which three are fixed with wild-type individuals, and only the second one is fixed with mutants. We are interested in finding the fixation probability of a mutant when the migration network M is initialised with 1 mutant deme with relative fitness *r, ϕ*_1_(*r*, M). Since M and *r* are constant, we will refer to *ϕ*_1_(*r*, M) as *ϕ*_1_ for brevity.

Let the metapopulation be in a state *α* with *x* mutant demes, i.e., *α* ∈ A_*x*_. Let 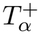 denote the probability of transitioning from *α* to any state *β* ∈ A_*x*+1_. Then,

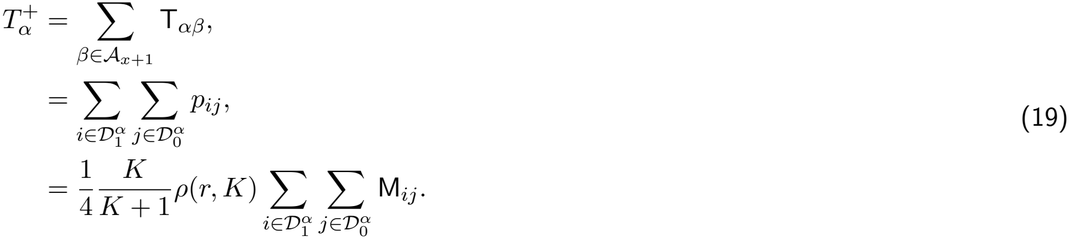

Similarly, 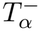, the probability of transitioning from *α* to any state *β* ∈ A_*x*−1_ is given by

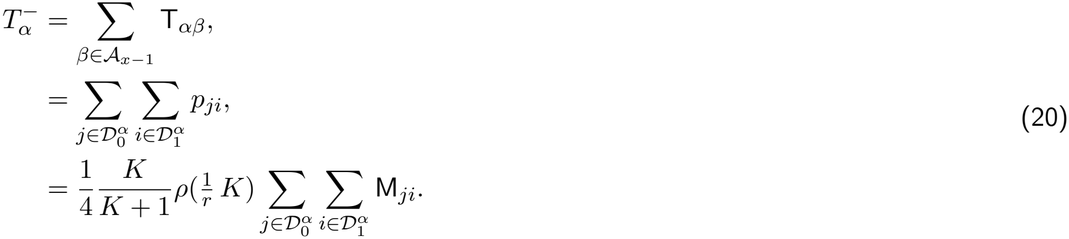

Let *ϕ*_*x*_(*r*, M) be the fixation probability of mutants when starting with a state with *x* mutant demes. Therefore,

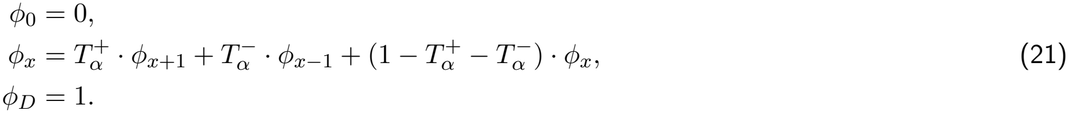

Let *ψ*_*x*_ = *ϕ*_*x*_ − *ϕ*_*x*−1_. Then, 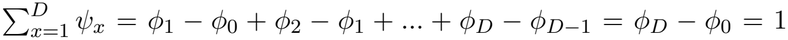 . Rearranging Equation 21, we find 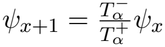 .

The fraction

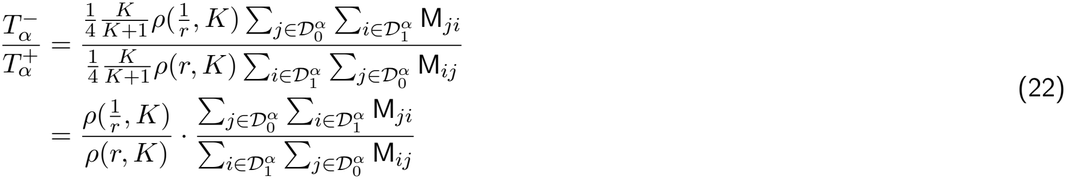

simplifies further: Since all M_*ij*_ = M_*ji*_,

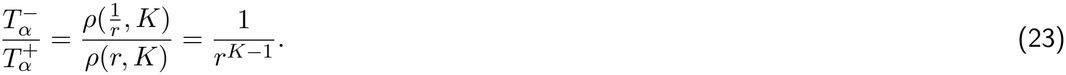

Thus, the value of the ratio ^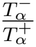^ is independent of *α*. Therefore, we can drop the subscript *α*, and say _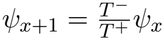_ This implies that 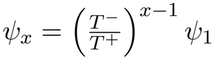. Since 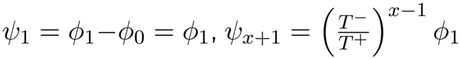 . We know that

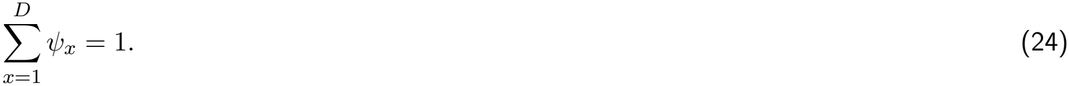

Substituting *ψ*_*x*_ with 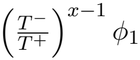, we get

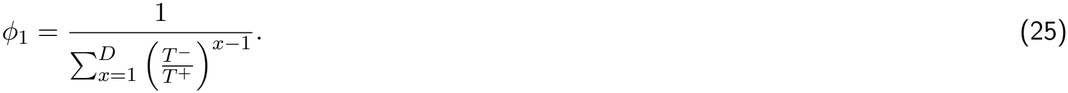

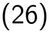

Substituting 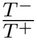 with 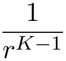, we get

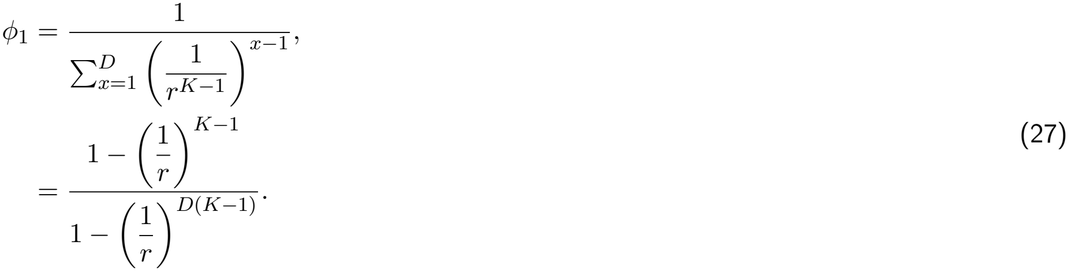

Thus,

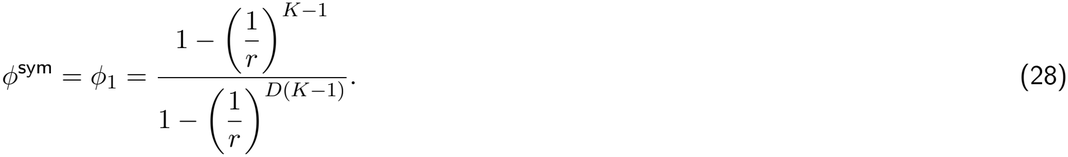

### 6.3 Magnitude of effects of asymmetric migration on fixation probability

**Figure A1:**
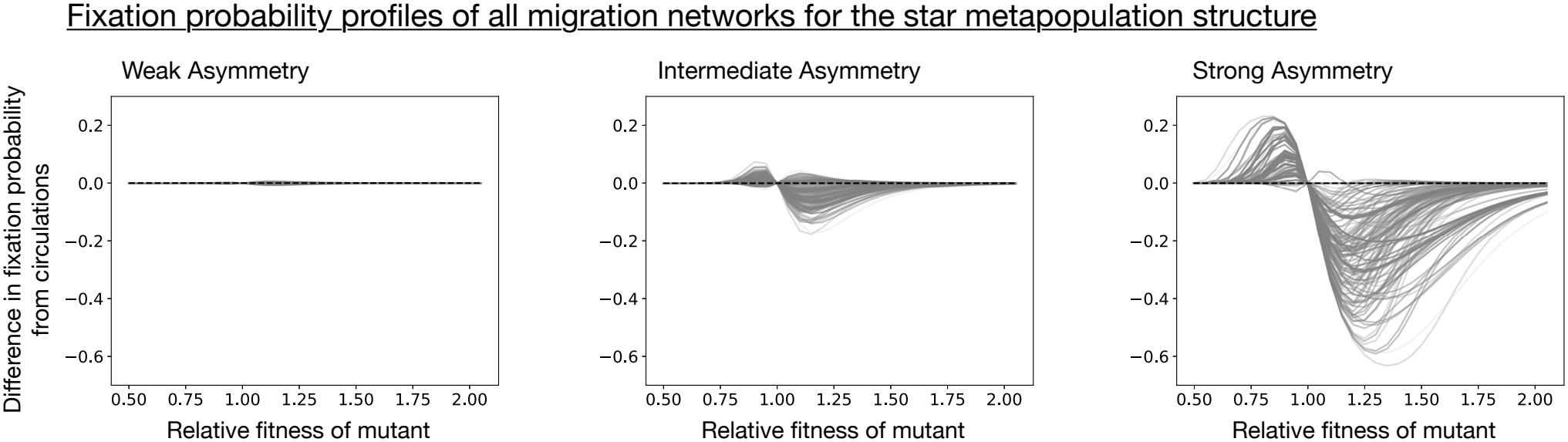
Effect of different levels of migration asymmetry on the star metapopulation structure. Each panel shows the fixation probability profiles for all migration networks of the star metapopulation structure, in a given level of asymmetry. The magnitude of differences in fixation probability from circulations increases with the level of asymmetry.

### 6.4 Sensitivity analysis

**Figure A2:**
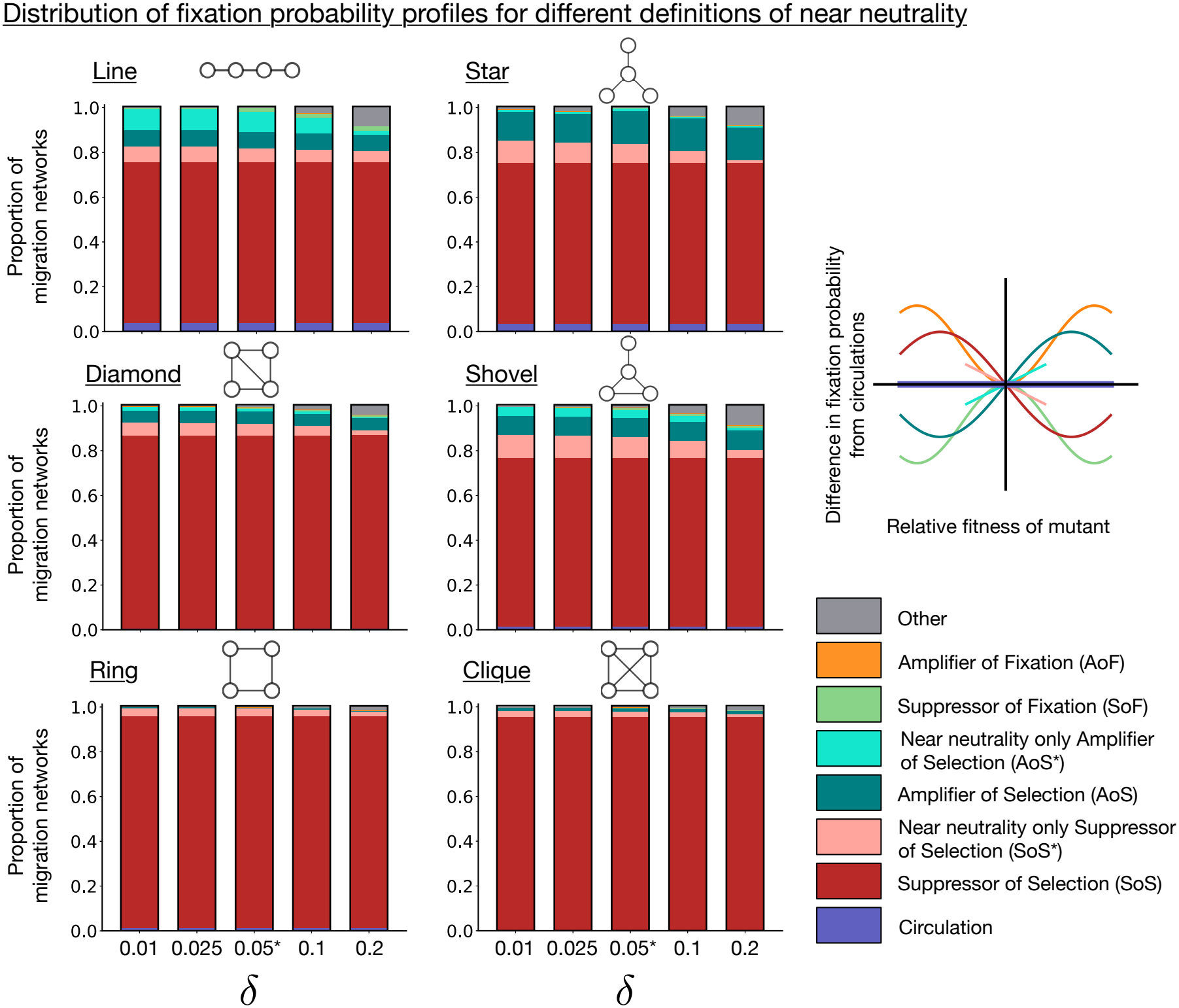
Effect of different windows of near neutrality (*δ*) for intermediate level of migration asymmetry on the fixation probability profile. Each panel shows the distribution of fixation probability profiles across all migration networks for each metapopulation structure at an intermediate level of asymmetry, across different windows of near neutrality. The distribution of fixation probability profiles remains almost unchanged upon reducing *δ* below 0.05. However, upon increasing *δ*, the number of AoS* and SoS* decreases.

**Figure A3:**
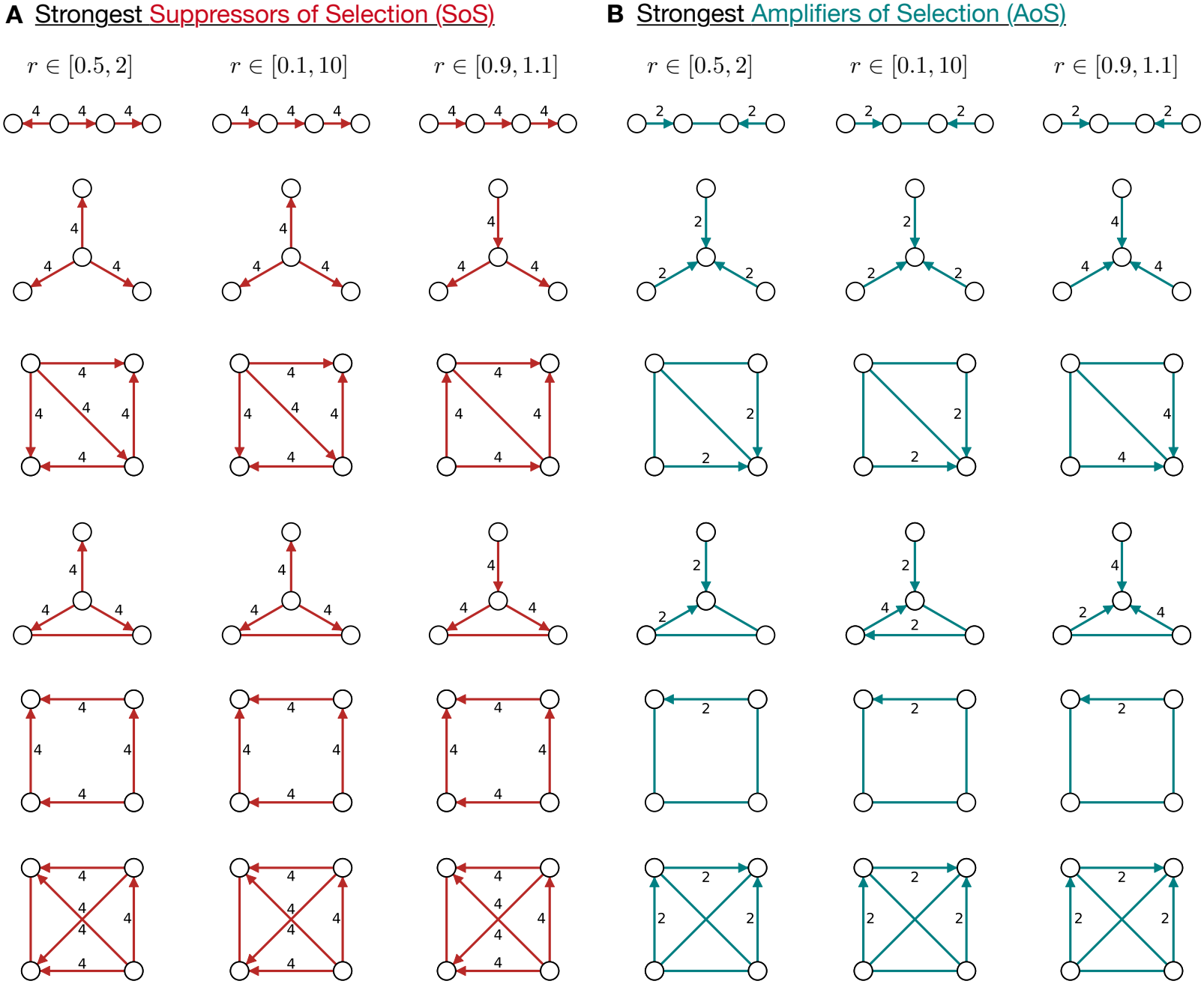
Strongest SoS and AoS under different fitness ranges for intermediate level of migration asymmetry. The undirected links represent symmetric migration while the arrows represent asymmetric migration in a particular direction. The labels on the arrows are the factor by which migration is biased in that direction, i.e., the label on an arrow from deme *i* to deme *j* is ^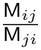^ . **A. Strongest SoS**. For a logarithmic fitness range, *r* ∈ [0.1, 10], the strongest SoS have migration biased from hubs to demes with less neighbours. For a narrow fitness range *r* ∈ [0.9, 1.1], the migration pattern in the strongest SoS is such that a single deme becomes the source of migrants in the metapopulation structure. **B. Strongest AoS**. Under both logarithmic and narrow fitness range, the strongest AoS have migration biased towards the hubs.

### 6.5 Deme dynamics under frequent asymmetric migration

**Figure A4:**
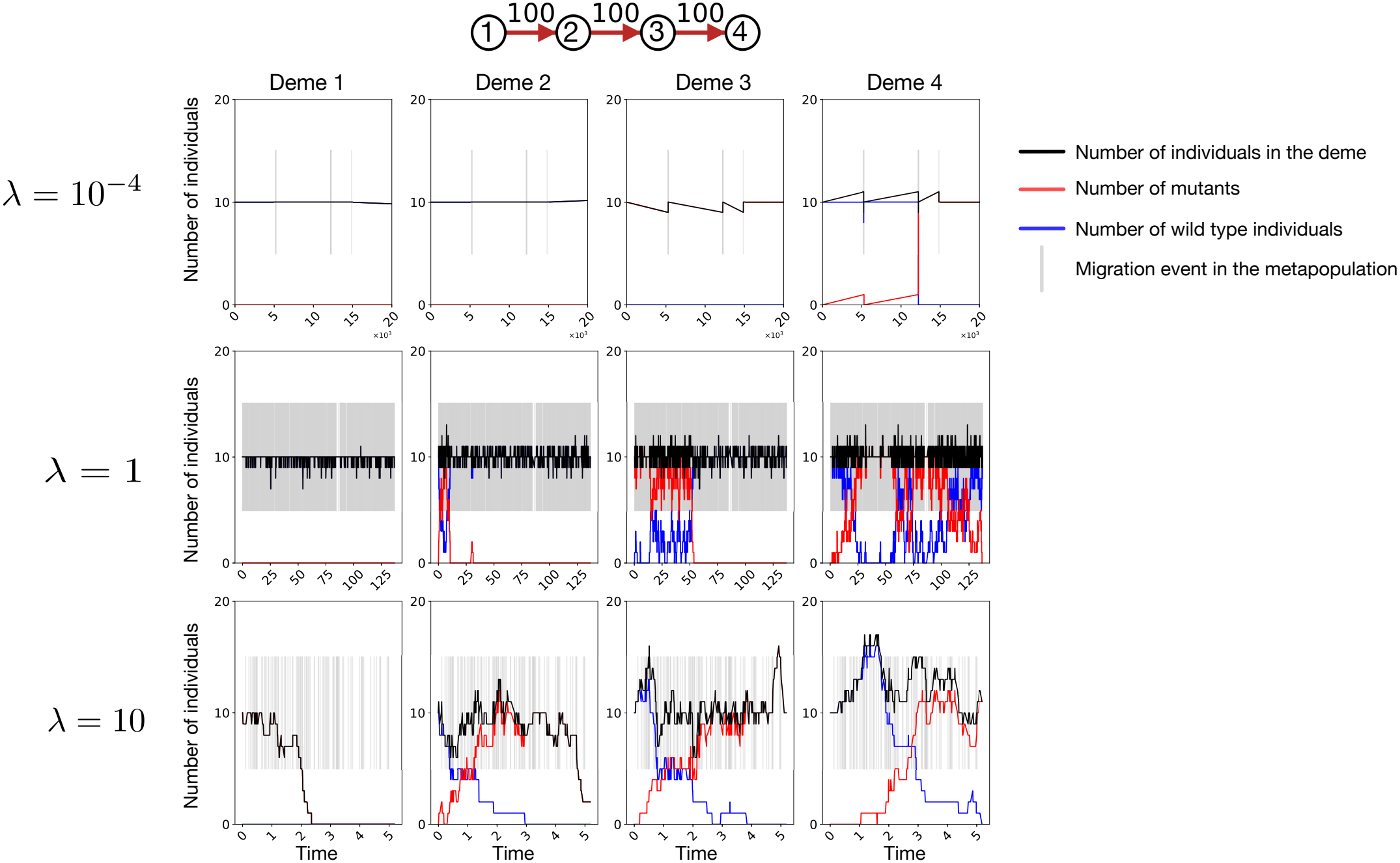
Time series of a single run of the simulation for the strongest line SoS for different migration rates, *λ*. Each panel shows the time series for individual demes as numbered in the network shown on the top. The black line shows the total population size, while the blue and red lines show the total number of wild-types and mutants in the deme, respectively. The vertical grey lines mark the times when any migration event takes place in the metapopulation. The top row shows one run of the simulation for *λ* = 10^−4^. For *λ* = 10^−4^, we truncated the time series at T = 20× 10^3^, to improve visibility. When migration is rare, *λ* = 10^−4^, then the deme size remains at the carrying capacity for most of the time. The fixation or extinction (absorption) of a migrant is never interrupted by a migration event (marked by vertical grey lines). The middle row corresponds to *λ* = 1. Here, migration events occur quite frequently, leading to some fluctuation in the deme sizes. The absorption dynamics of a migrant is often interrupted by subsequent migration events. The bottom row shows a single run of the simulation for *λ* = 10. When migration is so frequent, it leads to large fluctuations in deme sizes. The birth-death dynamics are unable to compensate for these fluctuations in the deme size, because migration occurs much more frequently than birth-death. This may even lead to deme extinctions, essentially changing the metapopulation structure itself! This is why we restrict our analysis of calculating fixation probabilities to *λ* = 1.

## Acknowledgements

We are grateful to the members of the Department of Theoretical Biology for creating a supportive environment for scientific thought and discussion.

## Data availability statement

The source code and data used to produce the results and analyses presented in this manuscript are available from Zenodo repository: https://doi.org/10.5281/zenodo.24349012.

